# Fused-LASSO discovery of critical weather windows for global maize yield

**DOI:** 10.64898/2026.12.11.773298

**Authors:** John S. Park, Salar Mahmood, Gaby Oliver, Anna M. Szyniszewska

## Abstract

When weather affects crop yield is usually decided before the data are consulted. Predictors enter yield models as seasonal or monthly aggregates, or as indices selected for their presumed relevance. Both choices limit what can be found: aggregates dilute effects shorter than the chosen interval, and indices can only be confirmed or rejected, leaving unanticipated ones invisible. We ask instead how to utilise daily weather of growing seasons to discern which periods the data themselves distinguish as critical windows. We devise a method based on total-variation (fused-LASSO) regularisation, using daily weather on a thermal-time scale. Contiguous windows arise from the estimator itself rather than from a rule applied to selected features, and discovery requires a single fit with no candidate intervals proposed. We apply it to a dataset of 5,618 site-years of maize trials worldwide, and discover critical precipitation and temperature windows by the stability of signal under resampling. The procedure recovers the vulnerabilities maize physiology anticipates, but locates them at finer resolution than phenological stage-level knowledge provides and orders them by relative importance for yield. It also returns an early-season excess precipitation window that analyses of this kind rarely report. The critical windows dissolve under a permutation null, and are robust across a suite of sensitivity analyses. Because the windows are expressed in thermal time, they denote the same developmental position in any climate and transfer without re-derivation. The procedure is also readily transferable to crops and regions where yield records exist but critical windows have not been established.

## 1. INTRODUCTION

Agricultural systems are among the most climate-exposed of human activities, and much of that exposure is a matter of timing. A crop does not respond to the growing season as an undifferentiated whole: its sensitivity to temperature, water deficit and excess changes as it moves through stages of its development, and the periods when a particular stress is most damaging are often narrow and specific [1–3]. Crop yield, in other words, is influenced less by the growing season’s average conditions than by whether the right weather coincided with the few stages that are particularly sensitive to the unfavourable weather. Climate change acts on this coupling; the shifts in timing, frequency and intensity of weather extremes increase the scope for misalignment [4,5]. Anticipating when during the growing season the final yield harvest is most at risk therefore requires resolving two linked questions at sub-seasonal resolution: when in a crop’s development it is most vulnerable, and which weather variable it is most vulnerable to. Answering them identifies the critical windows (henceforth CW) in which weather most strongly impacts the ultimate crop yield outcome at the end of the season.

Recovering these windows empirically is a high-dimensional problem. Daily weather across a growing season presents an overwhelming number of candidate predictors and aggregation periods, and the number of features can quickly approach the order of yield observations available to constrain them [6,7]. Adjacent days are also strongly collinear — one day’s rainfall and the next day’s are not independent — so ordinary regression on the full daily record is both unidentifiable and unstable. The conventional response has been to reduce the predictor space before modelling, in one of two ways. The first aggregates weather into seasonal or monthly means, minima or maxima, or into a handful of expert-chosen indices such as growing-degree-days or extreme-degree-days; this is tractable and interpretable, but it can obscure exactly the short, stage-specific effects one may not know *a priori*, and it presupposes the domain knowledge needed to choose the aggregation, foreclosing the discovery of unexpected drivers [6–8]. The second uses flexible machine-learning models that ingest the high-dimensional data directly; these capture nonlinearity well but are prone to overfitting spatiotemporal structure, extrapolate poorly beyond the training distribution, and are difficult to interpret [9–11].

Between these two sits a middle ground: regularised linear regression, and the least absolute shrinkage and selection operator (LASSO) in particular [12]. By penalising the sum of absolute coefficients, LASSO drives many coefficients to exactly zero, performing automatic feature selection: it yields a sparse, still-interpretable model, controls the collinearity and overfitting that defeat ordinary regression in this setting, and does so while retaining the extrapolation behaviour of a linear model [13]. LASSO has accordingly been adopted for crop-weather modelling by a small but growing body of recent work [7,14–16], motivated in part by the argument that drivers which improve predictive performance robustly, across environments or held-out periods, are more plausibly the real ones. Existing work in this area mainly differs along two axes: whether the features — the weather periods and forms that enter the model — are fixed in advance by expert knowledge or discovered from the data, and whether the estimator is a sparse linear regression or a machine-learning pipeline.

Heilemann et al. (2024) [7] apply LASSO (with λ selected by 10-fold cross-validation under the ‘λ_1SE_’ rule) to crop-yield anomalies across German districts, but their predictors are pre-specified extreme-event indicators: counts of days crossing crop-specific temperature and precipitation thresholds, admitted only in the growing-season months judged relevant *a priori*. They then use LASSO, which selects among these expert-defined features but does not discover the features itself. Sweet et al. (2026) [6] instead discover features through simulations, generating candidates from randomly sampled time intervals, selecting them with tree-based models under temporal cross-validation, and condensing them by agglomerative clustering into a small driver set for a parsimonious classifier — but their target is binary yield failure (yield below a percentile threshold) evaluated largely on simulated maize growing in the United States (US).

Neither approach aligns observations by phenological stage, as neither needs to. Heilemann et al. index weather by calendar month, which is workable within a single country where a given stage falls at much the same date everywhere. Sweet et al. index by days from planting, which removes variation in sowing date but not variation in the rate of development due to variation in the length of the growing season across various agroecological zones; across the US maize belt the two stay close enough, but a global panel spanning wide gradients of climate and season length breaks that correspondence. Indexing by calendar date or by elapsed days in such a panel averages distinct stages together, blurring the critical windows our analysis is designed to find.

Accordingly, we identify critical weather windows for maize with an extension of LASSO called ‘fused LASSO’ applied to phenologically aligned, climatology-normalised weather across a global panel of trial observations, pairing features discovered from the data with a sparse linear estimator — the combination neither prior approach adopts. The fused LASSO augments the sparsity penalty with a second penalty on the difference between adjacent coefficients [17]. The solution is therefore both sparse and piecewise-constant in developmental time, so that contiguous critical windows emerge directly from the estimator rather than being pre-specified (as in Heilemann et al. [7]) or assembled through a separate feature-generation and clustering stage (as in Sweet et al. [6]). To make developmental time comparable across sites, we align weather not by calendar date but by accumulated growing-degree-days from sowing, and we express daily weather as deviation from each location’s long-term climatology (each day’s focal-year value minus its average over 1980-2024), so that predictors describe unusual weather for a given location and stage rather than raw magnitude. These deviations share similarities to extreme-event indicators used elsewhere in the literature, which are likewise defined relative to local climatology and recovered by thresholding them. Here we retain the full continuous range of predictors, and also model yield on its continuous scale rather than as a binary failure. Because our data are observational rather than simulated, we cannot test recovered windows against known model inputs, as Sweet et al. can. We assess them instead against established crop physiology, their stability across repeated subsamples, and a suite of null and sensitivity analyses.

Our estimator returns critical windows directly, without pre-specified features or a separate feature-generation stage that previous work required. The validation protocol offers a way to earn confidence in discovered windows where no simulation provides an answer key. The windows that survive our stress tests fall in the growth stages that we would expect based on biological knowledge of maize physiology, and resolve within those stages when exactly the sensitivity actually lies. They also include windows that a pre-specified feature set would not have contained, and they come ordered by relative magnitude, so the question answered is not only when the crop is vulnerable but how much each window matters. The growth stages that cannot tolerate unfavourable weather are few and narrow, and a shifting climate offers no assurance that they stay where established agronomy expects them. A procedure that re-derives those vulnerable stages from observation offers a way to keep pace with such shifts, and a guidance for crops whose agronomy is less explored.

## 2. METHODS

### 2.1 Maize yield data

Field observation data on historical maize yields globally were compiled by searching five data repositories: Figshare, Harvard Dataverse, GARDIAN, Zenodo, and Dimensions. Search terms (“maize”, “maize production”, “maize yield”, and “maize yield loss”) were used returning 6,955 datasets. We excluded datasets that lacked grain yield data, contained predicted or gridded rather than field-observed values, were not publicly available under CC0 or CC BY licences, or lacked location or year of measurement. This resulted in 474 datasets, comprising 233,694 unique yield observations from 76 countries between 1959 and 2022. DOIs and source repositories for each constituent dataset are recorded in [18]. We added 46,057 observations from 32 locations in Mexico (2010-2023), obtained from CIMMYT through personal communication, bringing the total to 279,751 observations. To limit the influence of older data and long-term agronomic change, we retained only observations from 1981 to 2023 (n = 271,338).

The datasets were merged into a single database of maize yields and associated agronomic information available in original datasets. Yields reported in different units (e.g., tonnes, kilograms, or bushels per hectare, acre, feddan, or square metre) were converted to t/ha. Coordinates were taken from the datasets or their associated publications. For records with only a locality name, we georeferenced the site, region, or research station using Google Maps and selected the nearest point outside urban or built-up areas. Sowing was recorded in months, and for our daily growing degree day (GDD) accumulation, we started on the first of each recorded month.

Trials at the same site and year share identical weather but differ in treatment, replicate and management, and their yields are also reduced by factors unrelated to weather, such as pest damage, management choices or limited nutrient supply. To isolate weather effects as far as possible, we took the 95^th^ percentile of yield across all trials in each site-year, approximating the yield achieved under that year’s weather when other constraints are least limiting. Reducing each site-year to a single value also prevents heavily trialled site-years from dominating the fit.

Lastly, we excluded sites observed in only one year, which carry no within-site variation (see section 2.5). This left 1,681 of 7,217 sites, contributing 5,618 site-years to the analysis.

### 2.2 Weather data

We extracted daily maximum temperature, minimum temperature and precipitation from the ERA5-Land [19] reanalysis for every trial location, hereafter a “site”. We took daily mean temperature as the average of the daily maximum and minimum, and computed each site’s long-term daily climatology as the mean of each calendar day’s value over 1980–2024. We excluded a small number of coastal sites where temperature extraction failed across the whole record. Because maize sown late in the calendar year can be harvested in the following year, we assembled weather relative to the harvest year: for sowing in June or later, we took daily values from the sowing month onwards from the preceding calendar year.

### 2.3 Phenological alignment in thermal time

Sensitivity to weather depends on developmental stage, and the calendar timing of a stage varies widely across sites. We therefore aligned the growing season in thermal time, computing growing degree days (GDD) from each site’s climatological daily mean temperature (*T̅_d_*):

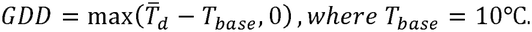

We accumulated GDD from the first day of the sowing month, and divided the growing season into 30 consecutive bins of 50 GDD, up to 1500 GDD, which spans roughly emergence to physiological maturity for maize. We accumulated GDD past 31 December where needed, and excluded sites whose climatology does not reach 1500 GDD within a year. We fixed each bin’s dates per site from the climatology and applied them to every year at that site.

This design assumes that the variety grown at each site is adapted to, or chosen for, that site’s climate and typical rate of heat accumulation, so that bin *j* corresponds broadly to the same developmental stage everywhere. Because the bins do not shift with a given year’s temperatures, the analysis does not capture year-to-year variation in the pace of development, which we discuss as a limitation.

We related the discovered critical windows to maize developmental stages using thermal time requirements typical of the US Corn Belt [4,20], converted from Fahrenheit to Celsius degree-days. Cultivars differ widely in thermal time requirements and in growing season length across the regions represented here; therefore the mapping is approximate and serves only to aid reading of the figures; no part of the analysis depends on it.

### 2.4 Weather deviations relative to long-term local climatology

For site-year *i* and bin *j*, the predictor *x_ij_* is the mean daily value of a weather variable over the bin’s days minus the site’s climatological mean over the same days. We used deviations from each site’s own climatology because sites differ widely in their typical conditions: the same rainfall or temperature can be typical at one site and limiting at another. Deviations put all sites on a common scale, measuring how much wetter or warmer than normal a stage was for that site. This follows from the adaptation assumption above: if local varieties and practices are matched to local climate, yield should respond to departures from local normal conditions rather than to absolute values. We analysed four weather variables in separate models: precipitation and daily maximum, minimum and mean temperature.

### 2.5 Within-site design

A critical window claim concerns how yield at a given site responds when a stage is unusually wet or warm there. A model fitted to the pooled panel mixes this with differences between sites, which also differ in soils, varieties and management. We therefore demeaned yield and every predictor within site before fitting, where *s*(*i*) is the site of site-year *i* and the means are taken over the years that site was observed. This is equivalent to fitting a separate intercept for each site. Demeaning complements rather than duplicates the deviation step. Each site is observed in only some years, and a site whose trial years happened to be wetter than its long-term normal has deviations that average above zero; demeaning removes this offset. The long-term climatology still standardises each bin’s scale across sites, defines the bin boundaries, and is the reference for the excess and deficit analysis (Section 2.10).

We did not detrend yield. Within sites, yield was essentially uncorrelated with year (r = 0.02), as were season-mean deviations of maximum temperature (r = 0.07) and precipitation (r = −0.01), so a shared trend in technology or climate cannot explain a material part of the estimates.

**Figure 1.**
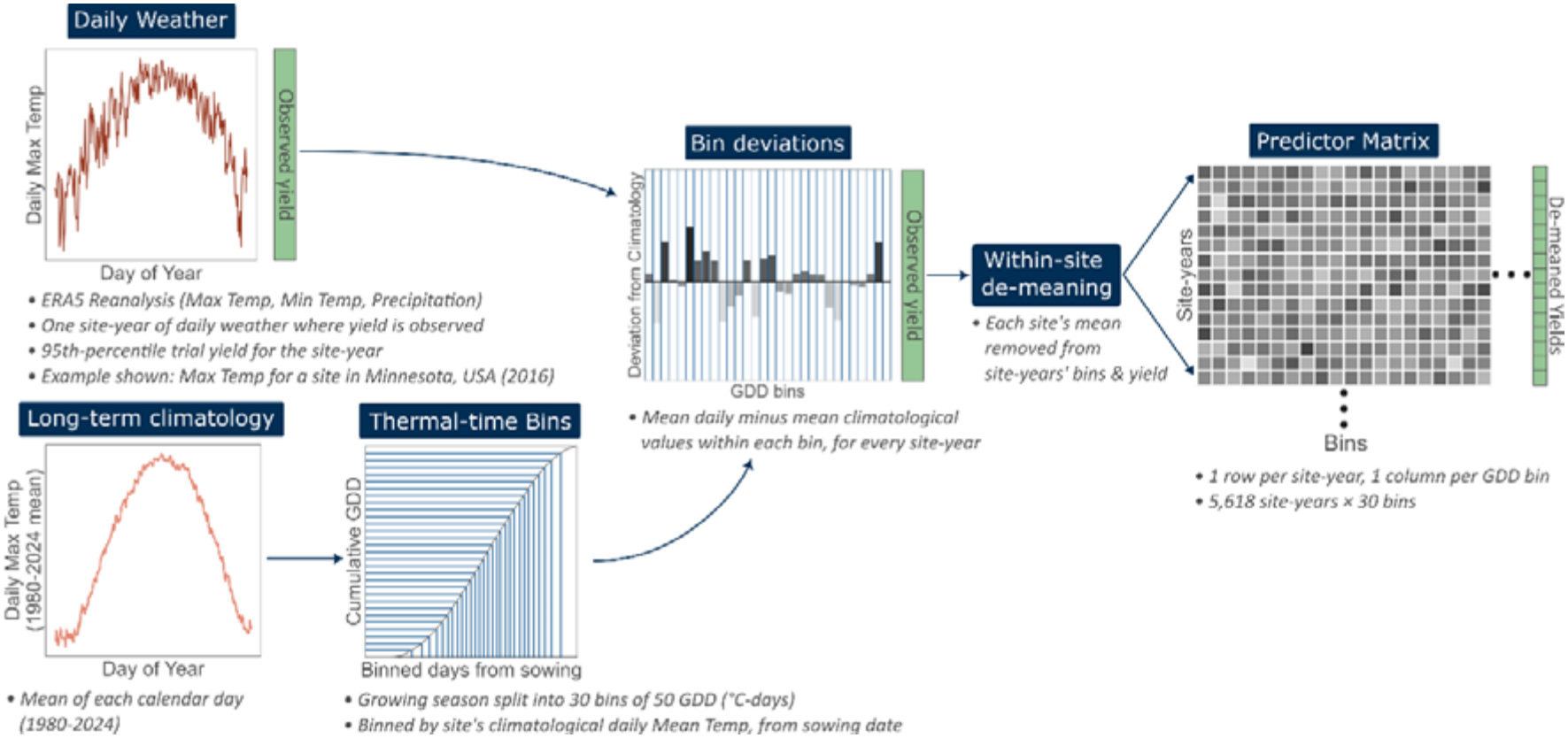
Schematic of feature panel engineering. Daily weather (precipitation and maximum, minimum, and mean temperature) for each site-year with a yield observation is aggregated into a growing degree day (GDD) bin, which aligns the growing season in thermal time across sites. For each site, we (1) compute a long-term climatology as the mean of each calendar day’s value over 1980-2024; (2) accumulate GDD from the climatological daily mean temperature, starting at the site’s sowing date, and divide the season into 30 bins of 50 GDD (°C-days), up to 1500 GDD; and (3) for each bin, subtract the mean climatological value over the bin’s days from the mean observed value over the same days. Bins therefore represent that year’s weather deviation from the site’s typical conditions at the same developmental stage. Because bin dates come from the climatology, they are fixed per site and identical across years. Yield (green bars) is carried alongside the predictors. Each site’s mean, taken over the years in which it was observed, is then removed from its yields and from every bin, so that the fused LASSO fitted to within-site variation only. Rows of the resulting predictor matrix are site-years and columns are GDD bins.

### 2.6 Fused LASSO model

LASSO (Least Absolute Shrinkage and Selection Operator) is a regularised regression method that estimates coefficients and performs feature selection by shrinking some coefficients to exactly zero [12]. LASSO is most often deployed as a sparse prediction model, where the estimated coefficients are a means to a fitted model rather than the object of interest. We use LASSO for feature discovery rather than prediction: the coefficient profile is the result in itself, and they locate the critical windows, periods of the growing season whose weather is most strongly associated with yield. LASSO estimates:

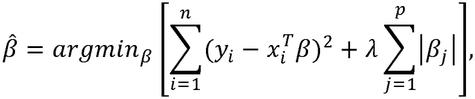

where *y_i_* is the yield of site-year *i*, *x_i_* the vector of predictors (bin deviations), *β_j_* the coefficient for bin *j*, and *λ* the strength of regularisation. Larger *λ* shrinks more coefficients to zero. We fitted all analyses reported in the main text to the within-site values *ỹ_i_* and *x̃_ij_*, the within-site centred yield and bin deviations as defined in section 2.5. Because we are working with deviations, *x_i_^T^β* represents the within-site yield deviation.

Adjacent bins represent adjacent periods of development, so their effects on yield are expected to be similar, and their predictors are also correlated, which makes independently estimated coefficients unstable. The fused LASSO [17] addresses both by also penalising differences between adjacent coefficients:

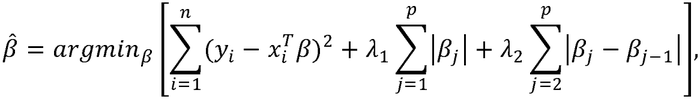

where *λ*_1_ controls coefficient sparsity and *λ*_2_ controls fusion, the penalty on differences between adjacent coefficients, which pushes neighbouring bins toward equal values. We set *λ*_1_ = 0 and tuned *λ*_2_, hereafter simply *λ*. This fusion-only form of LASSO, also known as ‘total-variation regularisation’, makes the coefficient profile (the coefficients across the 30 bins) piecewise constant, with interpretable boundaries determined by the data rather than hypothesised *a priori*. Because fusion alone does not drive coefficients to exactly zero, we required a separate criterion for feature discovery: we identified windows from the stability of coefficient signs (Section 2.8) rather than from which coefficients are zero. At large *λ* all bins share one coefficient, equivalent to a model on a single season-aggregate predictor; at small *λ* each bin is estimated nearly independently. We fitted the full solution path with *fusedlasso1d* in the R package *genlasso* [21].

Because *fusedlasso1d* fits no intercept, we centred the predictors and yield on the rows of each fit and added the training mean back to predictions. We divided each predictor by its root mean square (RMS), computed once per analysis and held fixed across all fits, so that *λ* is comparable between the full-data fit, cross-validation folds and subsamples. Coefficients are therefore per-RMS unit of each bin’s deviation, close to one standard deviation. We did not convert them to physical units: they are shrunk partial effects estimated jointly across correlated bins, and a per-unit rate would imply deviations far greater than those observed. We interpret the timing, direction and relative magnitude of effects.

### 2.7 Choice of regularisation strength

We chose *λ* by repeated cross-validation on a grid of 30 values spaced evenly on the log scale across the full-data solution path. We ran ten repeats of ten-fold cross-validation, each repeat with a different random assignment of site-years to folds, refitting on the training rows with centring estimated on those rows only. We averaged the ten CV-error curves and took *λ_min_* as the minimum of the average, which pools noise across repeats and gives a more stable choice than averaging each repeat’s minimum; the spread of per-repeat minima shows how well determined *λ_min_* is.

We compared the selected model on the same folds with two benchmarks: a no-weather model that predicts each site-year by its site mean, and the fully fused model, which uses only season-average weather. The first asks whether weather improves prediction at all; the second asks whether the timing of deviations adds information beyond their seasonal average, which is the comparison that matters for window discovery.

### 2.8 Stability of the recovered profile

Not every feature of a fitted profile is reliable; some reflect particular years that happen to be in the panel. We therefore assessed which parts of the profile persist when the data change, following the stability-selection principle of refitting on repeated subsamples and retaining only what recurs [22]. That procedure records how often each coefficient is selected, which cannot rely on fusion penalty alone because differences between adjacent coefficients are shrunk but no coefficient is ever set to zero. We thus track the sign of each coefficient instead of its presence.

We drew 50 subsamples, each containing a random half of the years with all of their site-years, and refitted the model on each across the full *λ* grid. Subsampling years rather than rows asks whether a window depends on particular growing seasons. Within each fit we counted a coefficient as signed only if its magnitude exceeded 10% of the largest magnitude in that fit at the same *λ*. For each bin and *λ* we then computed the net sign score, the proportion of subsamples in which the coefficient was positive minus the proportion in which it was negative:

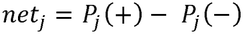

We classed a bin as stable if its net sign score, averaged over a band of ±0.5 in log *λ* around *λ_min_*, reached at least 0.7 in absolute value, and we defined a window as a run of consecutive stable bins with the same sign. Importantly, averaging over a band rather than reading a single *λ* guards against features that appear at only one level of regularisation. The 0.7 cut is a convention fixed before fitting rather than a calibrated error rate; the permutation test in Section 2.9 supplies the null against which the recovered profile is judged. Because the net sign score records direction and consistency rather than size, we additionally report each bin’s coefficient magnitude separately, from the full-data fit evaluated at *λ_min_*.

### 2.9 Permutation Test (Placebo control)

A reproducible profile could in principle be an artefact of the estimator, for instance of the fusion penalty acting on the predictor matrix and its correlation structure. We tested this with a permutation test serving as a negative control. Within each site we randomly permuted yields among years, which preserves the predictors and panel structure but breaks the link between a site-year’s weather and its yield, and repeated the stability analysis on this permuted panel with the observed analysis’s *λ* grid and *λ_min_*. The test therefore asks whether the profile could arise from the estimator and the correlation structure of the predictors alone, not whether the association is causal. We permuted within sites because a global shuffle would also scramble the site structure the design already controls for, giving a strawman-type null that is too easy to beat.

For each weather variable, we ran 10 stability analyses on permuted panels and, for comparison, 10 on the observed panel with different subsamples, each with 20 subsamples. We summarised agreement among runs as the median, over all pairs of runs, of the Pearson correlation between their net-sign-score profiles across the 30 bins, separately for observed and permuted runs. Individual bins can cross the stability threshold in permuted panels as often as in the observed panel, so the evidence against an artefact is the reproducible location and direction of stable bins, not their existence or magnitude. Because permutation also removes shared year and regional shocks, the test rules out artefacts of the estimator but not confounding by other global year-varying factors correlated with weather – but because this is a global analysis, the latter confounder is less likely.

### 2.10 Sensitivity analyses

Sites observed in few years have noisy means, so we repeated the analysis on sites with at least three, four and five years, reading the stability band at the main analysis’s *λ_min_* so that all subsets share the same regularisation. To test whether precipitation effects differ between wet and dry conditions, we split each deviation into an excess component, max(*x*, 0), and a deficit component, min(*x*, 0), and analysed each separately. The deficit component measures missed expected rain within a bin rather than drought *sensu stricto,* and each separate fit partly absorbs the omitted side of the response, so we treat these as sensitivity checks.

## 3. RESULTS

### 3.1 Data coverage

The compiled panel contains 7,217 sites, of which 5,536 were observed in a single year and 1,681 in two or more (Fig 2). The within-site analysis uses the latter, contributing 5,618 site-years over 43 years. Most analysed sites were observed in two years (902 sites), with 423 observed in three, 141 in four and 215 in five or more. Analysed sites span the main maize regions represented in the trial data, including North and Central America, West and East Africa, South and East Asia.

**Figure 2.**
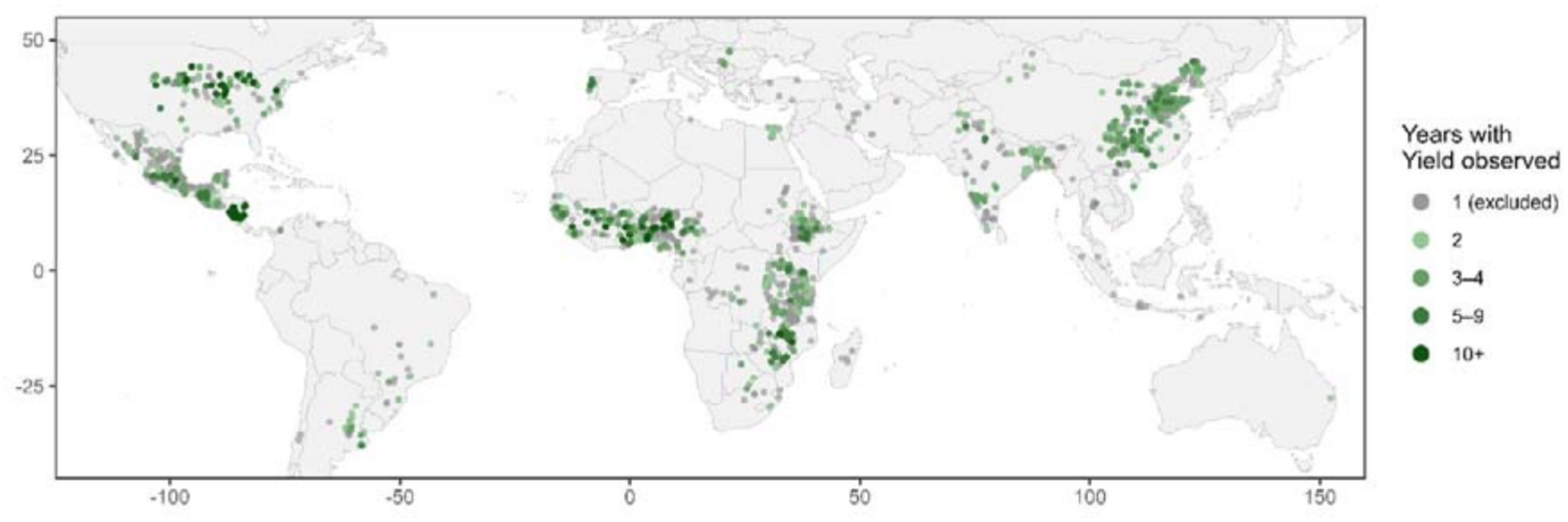
Map of yield observation sites in trial dataset. Points show locations of the 7,217 sites in the compiled data, coloured by the number of years of yield observations. Grey sites (1 year of observation) are excluded from the main analyses due to the within-site design.

### 3.2 Choice of regularisation and stability of coefficient profiles

Repeated cross-validation identified a clear optimum in regularisation strength for all four weather variables (Fig 3). Error curves rose on both sides of *λ_min_*, towards the unregularized profiles at small *λ* and towards the fully fused, season-average model at large *λ*. The per-repeat minima clustered tightly around the minimum of the averaged curve, spanning less than one unit of *log λ* for every variable, so the choice of *λ* does not depend on the particular assignment of site-years to folds. Allowing effects to vary across the season improved cross-validated prediction relative to a season-average model for every variable (Table S1).

**Figure 3.**
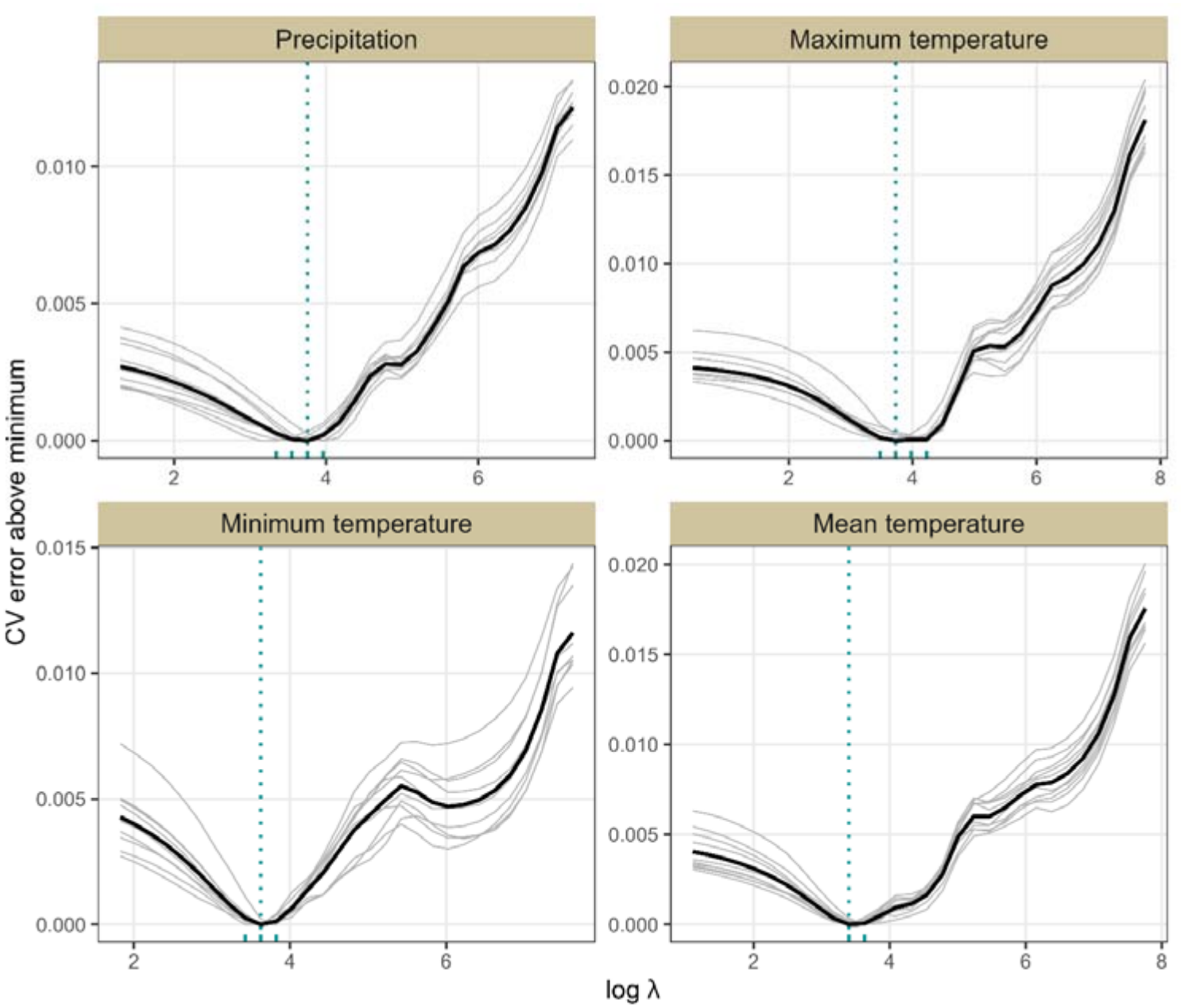
Selection of the regularisation strength (fusion penalty) by repeated cross-validation. Cross-validation error against the regularisation strength λ, fitted to within-site deviations, shows consistent minima for each weather variable. Grey lines show each of 10 repeats of 10-fold cross-validation, differing only in the random assignment of site-years to folds; black line is the average of the grey lines. Curves are plotted as error above each curve’s own minimum, so that their shapes can be compared across panels. The dashed line marks λ_min_, the minimum of the averaged curve, and the rug ticks mark the minimum of each individual repeat. Error rises towards small λ, where each bin is estimated nearly independently, and towards large λ, where all bins share a single coefficient and the model uses only season-average weather.

Net sign scores across 50 half-year subsamples revealed coherent, repeatable structure in all four coefficient profiles (Fig 4). Around *λ_min_*, contiguous runs of bins took the same sign in nearly every subsample, and these runs persisted across a wide band of *λ* rather than appearing at a single level of regularisation. At strong regularisation the profiles converged to the sign of the season-average effect, which was positive for precipitation and negative for all three temperature variables; at weak regularisation, isolated bins alternated in sign, reflecting the instability of nearly unpenalized estimates on correlated adjacent bins.

**Figure 4.**
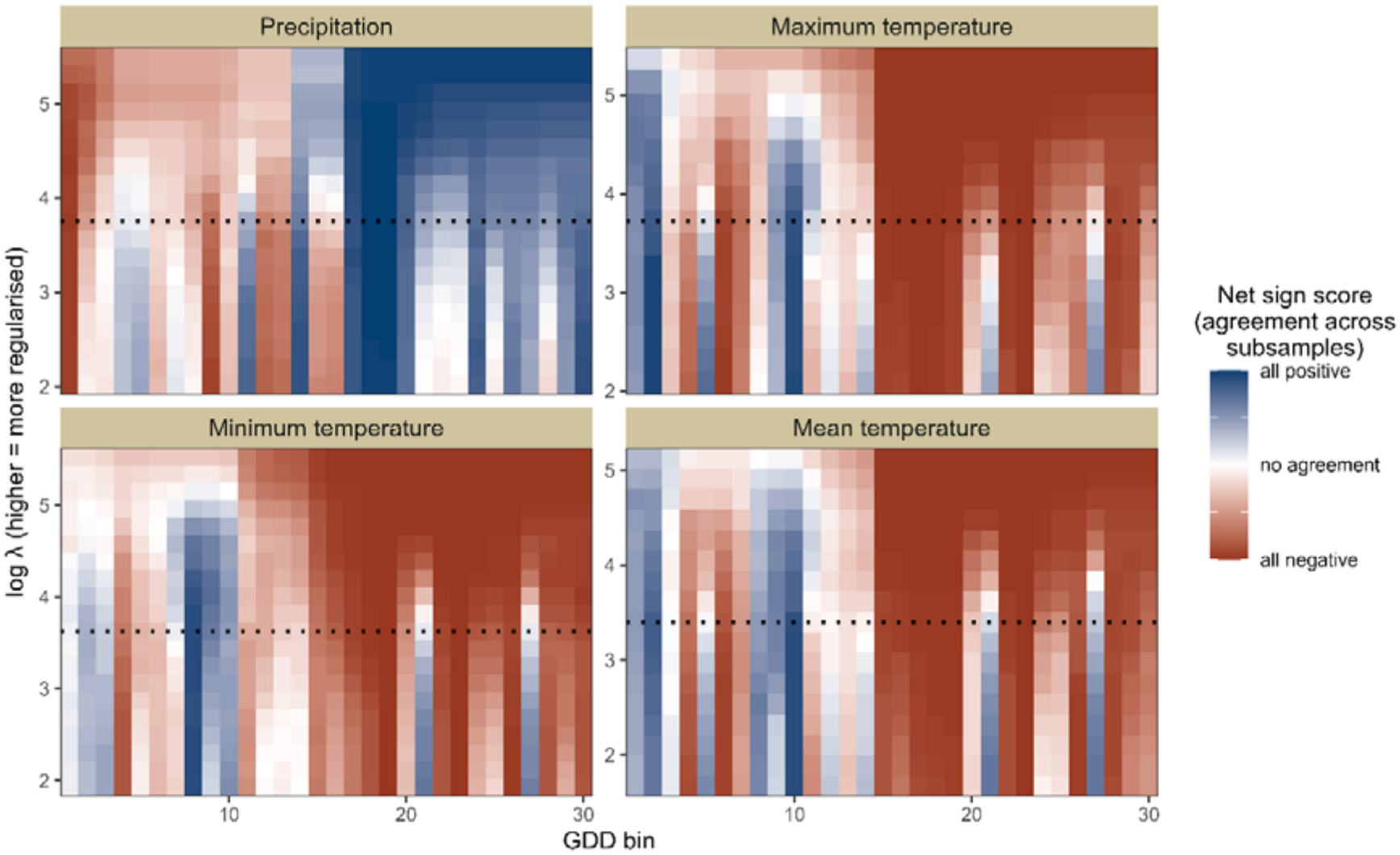
Stability of coefficient signs across subsamples. Net sign score for each GDD bin (horizontal) and regularisation strength λ (vertical), for each weather variable. The model was refitted on 50 subsamples, each containing a random half of the observed years. The net sign score is then the proportion of subsamples in which a bin’s coefficient was positive minus the proportion in which it was negative. Blue indicates that above-normal values are consistently associated with higher yield, red with lower yield, and white indicates no consistent sign. A coefficient counts as signed only if its absolute value exceeds 10% of the largest in that fit. The dashed line marks λ_min_ from Fig 3. Panels are cropped to ±2 in log λ around λ_min_.

### 3.3 Permutation test

Repeated stability analyses on the observed panel produced almost identical net-sign-score profiles, with median pairwise correlations of 0.96-0.97 across all four weather variables (Fig 5). When yields were permuted among years within each site, breaking the weather-yield link, this agreement disappeared: median pairwise correlations among permuted runs were 0.06 for precipitation, 0.08 for maximum temperature, 0.01 for minimum temperature, and 0.00 for mean temperature. Individual bins still cross the stability threshold in permuted panels, but at different locations and with different signs in each run. The reproducible profiles in the observed panel therefore depend on the link between each site-year’s weather and its yield, and cannot be generated as an artefact by the estimator and the correlation structure of the predictors alone.

**Figure 5.**
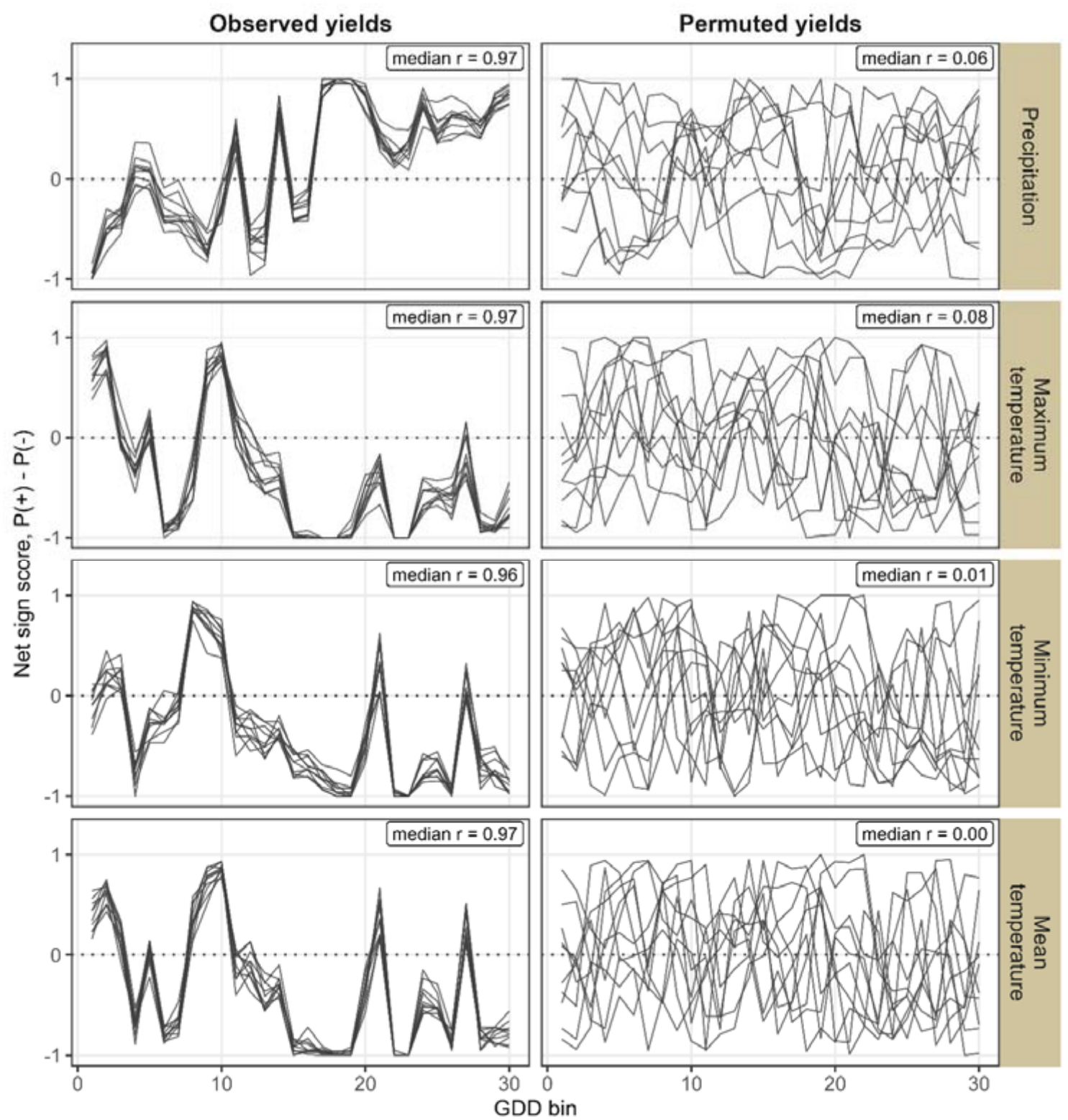
Permutation test. Net sign score profiles at λ_min_ for each weather variable, from ten runs on the observed data (left) and ten runs on data in which yields were randomly permuted among years within each site (right). Each line is one run of the stability analysis, using 20 subsamples. Permutation preserves the weather data and the panel structure but breaks the link between a site-year’s weather and its yield. Labels give the median Pearson correlation between profiles, taken over all pairs of runs within each panel. Observed runs are nearly identical to one another, whereas permuted runs agree neither with each other nor with the observed profile, indicating that the recovered structure cannot be artefactually produced by the estimator and the correlation between adjacent bins alone.

### 3.4 Critical weather windows

Stable growing degree day (GDD) bins for each variable, shown with block heights giving the coefficient from the full-data fit evaluated at *λ_min_*, were discovered (Fig 6). Bin positions are related to approximate maize developmental stages, which we describe below. However, as these are approximate and mainly derived from the US Corn Belt, and phenology varies across the world, these stages are only used for general orientation.

**Figure 6.**
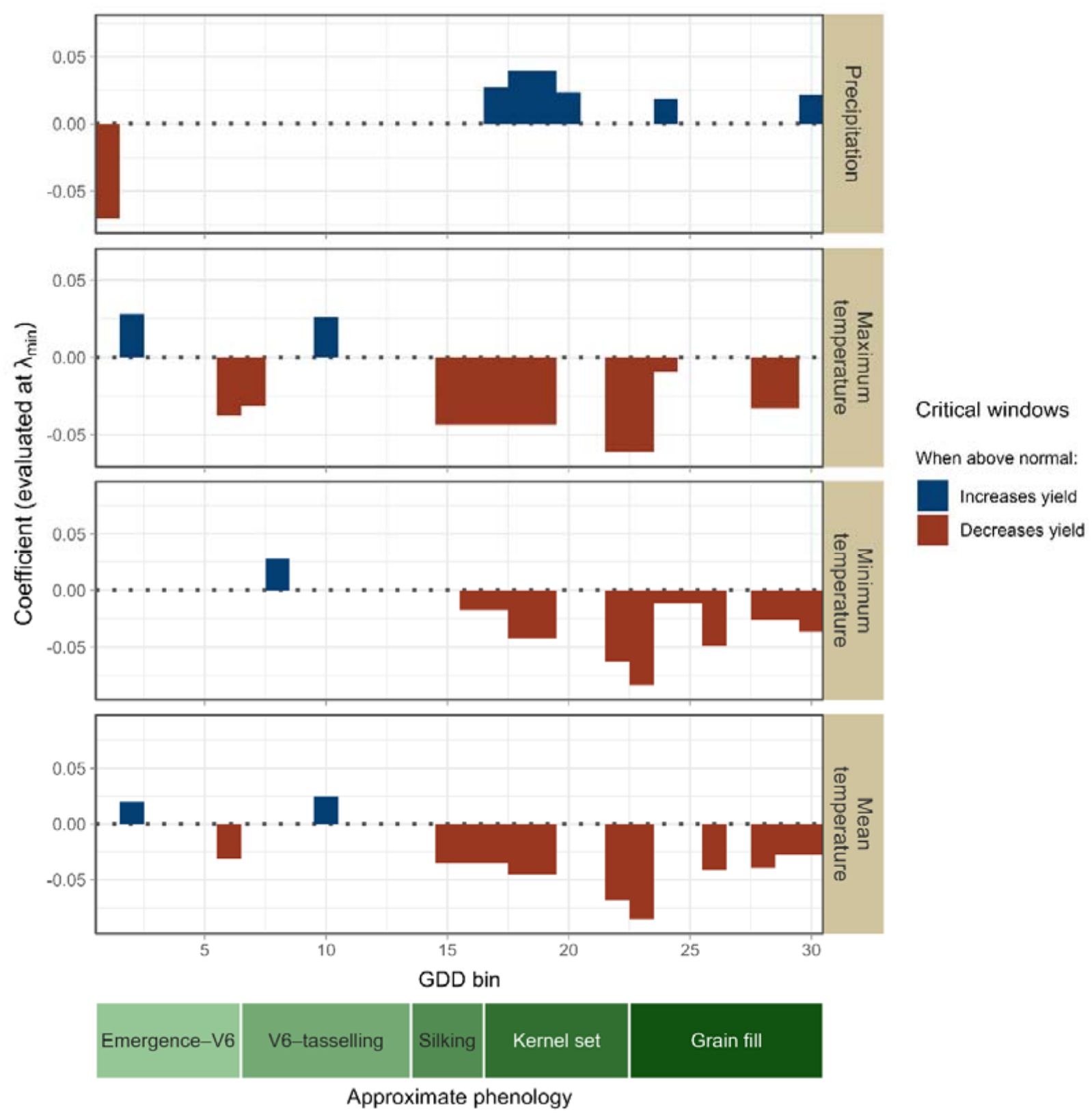
Critical windows for each weather variable. Bins whose net sign score, averaged over a band of ±0.5 in log λ around λ_min_, reached at least 0.7 in absolute value. Block height corresponds to the coefficient from the full-data fit at λ_min_, in units of one standard deviation of that bin’s deviation; blue indicates that above-normal values are associated with higher yield and red with lower yield. Bins without stable signs are blank. The bar below relates bins to approximate maize developmental stages *[4,20]*; these correspond to a mid-season hybrid and are indicative only, for visual guidance. All four variables change sign at around the same point in development, roughly between tasselling and silking.

#### Precipitation

Above-normal precipitation at the start of the season (bin 1, around sowing and emergence) was associated with lower yield (net sign score −0.96). A one-standard-deviation wetter bin there (about 0.29 mm/day above normal) was associated with about 0.07 t/ha lower yield, the largest coefficient in the profile. The strongest positive window spanned bins 17-20, from around silking into early kernel set, where wetter-than-normal conditions were associated with higher yield in every subsample at its core (net sign scores 0.90, 1.00, 1.00, and 0.79). A one-standard-deviation wetter bin at silking (about 0.34 mm/day above normal) was associated with about 0.04 t/ha higher yield. Smaller positive effects appeared during grain fill (bin 24, score = 0.74) and at the end of the season (bin 30, score = 0.74).

#### Temperature

The three temperature variables produced closely matching profiles. Warmer-than-normal conditions early in the season were associated with higher yield, in isolated bins between emergence and late vegetative growth (max temp: bins 2 and 10; min temp: bin 8; mean temp: bins 2 and 10). From tasselling onwards, the effects were consistently negative. For maximum temperature, a continuous window spanned bins 15-19, from just before silking into early kernel set, with net sign scores of −0.97 to −1.00, followed by a second window at bins 22-23 during early grain fill that carried the largest negative coefficients. Minimum temperature showed the same structure, shifted slightly later, with negative bins from 16 onwards, and the largest effects at bins 22-23 and 26, and a further run of negative bins through late grain fill (bins 28-30). Mean temperature generally combined the two. A short negative window also appeared in maximum and mean temperature during early vegetative growth (bin 6, and bin 7 respectively).

#### A shared transition around silking

Taken together, the four profiles generally and markedly all change sign at nearly the same point in crop development (Fig 6). Before tasselling, above-normal rain at sowing reduced yield and above-normal warmth tended to increase yield; from tasselling through grain fill, above-normal rain increased yield and above-normal temperature, by day and by night respectively, reduced yield. The window from silking into early kernel set (bins 17-19) was stable for every variable: wetter conditions increased, and warmer conditions decreased yield.

### 3.5 Sensitivity analyses

#### Minimum years per site

Within-site centring uses only the years observed at each site, so sites with short records contribute less information while making up most of the sites. To test which windows persist when the panel is restricted to longer records, we repeated the within-site analysis on subsets restricted to sites observed in at least three, four and five years. For each subset, we fixed *λ_min_* at the value selected in the corresponding main analysis, rather than re-tuning it. The cross-validation minimum is poorly determined on a small panel and shifts with sample size, so re-tuning would have varied the degree of smoothing between subsets and confounded any change in the windows with a change in regularisation. The restriction removes sites far faster than site-years: the ≥5-year subset retains 215 of 1,681 sites (13%) but 1,981 of 5,618 site-years (35%), raising the mean record length from 3.3 to 9.2 years.

For precipitation (Fig. S1), bins 17-19 (around kernel set) recovered stable positive coefficients in every subset, and bin 20 in all but the ≥3-year subset. Bin 1 (early emergence) and 30 (late grain fill) recovered stable coefficients in all but the ≥5-year subset. Bin 24 (early grain fill) persisted only up to the ≥3-year subset, making it the least supported of the precipitation windows. The ≥3-year subset also recovered a block of bins 25-27, and a negative coefficient at bin 2 that no other subset recovered, therefore it departs from other subsets in both directions.

For maximum temperature (Fig. S2), the negative windows spanning bins 15-19 (around silking and kernel set) and 22-23 (approximately at the transition to grain fill) recovered stable coefficients in every subset. Early-season features erode towards the stricter subsets: the positive bins 2 and 10 and the negative bins 6 and 7 are all absent from the ≥5-year subset.

We judged these subsets by the stability of the recovered windows rather than by cross-validated skill, because skill is estimated from progressively fewer sites as the year criterion rises. Across the full set of subsets, the most robust result is the mid-season response: above-normal precipitation during kernel set is associated with higher yield, and above-normal temperature from silking through kernel set with lower yield. This holds despite the heterogeneity in environments and varieties in the panel.

#### Excess and deficit precipitation

Precipitation deviations enter the main analysis as a single predictor, though waterlogging and drought damage crops through different mechanisms, therefore a bin’s coefficient describes the average response to wetter and drier conditions alike. To separate the two, we decomposed each predictor into its positive part, max(deviation, 0), which retains wet deviations only and sets dry ones to zero, and its negative part, min(deviation, 0), which retains dry deviations. The two parts sum up to the original predictor and preserve its sign convention: in all three fits a positive coefficient means yield increases as conditions become wetter, and a negative coefficient means yield decreases (Fig. S3). We refitted the within-site analysis separately on each part, decomposing before within-site centring so that the split between wet and dry falls at each location’s climatology rather than at its mean over the observed years.

The excess and deficit parts are positively correlated across observations, because the deficit is coded as a negative deviation from normal, and years with no deficit are, by construction, years with an excess. A response confined to one tail therefore produces a same-signed coefficient in the fit on the other tail, and a window recovered in both fits cannot be read as evidence of a symmetric response. A window recovered in only one fit is the informative case, since there the coefficient carried into the other fit stayed below the stability threshold.

Both fits matched the main analysis in sign: stable negative coefficients at bin 1 (early emergence) and stable positive coefficients at bins 17-19 (kernel set). By contrast, bin 14 (around silking) and bins 24-25 (around grain fill) recovered stable positive coefficients only in the deficit fit, indicating that yield falls when these stages are drier than normal but does not rise further when they are wetter than normal. Through bins 9-12 (around V6-tasselling), the two fits disagree, with the deficit fit recovering stable negative coefficients and the excess fit recovering coefficients of both signs in nearby bins; the main analysis recovered no stable window in this region, so the disagreement does not bear on a reported result. We recompute column scaling for each fit, so coefficient magnitudes are not comparable across the three panels, and only the sign and position of each window are.

#### Pooled panels

Within-site centring removes each location’s mean yield and mean deviation, so the remaining variation is year-to-year within a site. Fitting the same analysis without centring allows a coefficient to draw on contrast between locations as well. We restricted both panels to the same 1,681 sites and 5,618 site-years (only sites with ≥2 years of observation), so that the comparison isolates the effect of centring (Fig. S4).

For precipitation, the two fits disagree in sign over the bins that carry the main result. The pooled fit assigned a single negative coefficient to a block spanning bins 11–22, with no internal structure and no other stable window; that block contains the whole of the within-site positive window at bins 17–20.

For temperature, the two panels agree where the within-site analysis locates its strongest windows. Bin 17 recovered stable negative coefficients in both panels for maximum and mean temperature, as did bin 18 for minimum and mean temperature and bin 23 for minimum temperature. The pooled fits add large positive coefficients at bin 1 in all three temperature variables, which the within-site fits do not recover, and bin 19 reverses sign for minimum temperature, negative in the within-site fit and positive in pooled.

Pooling allows differences in mean yield between sites to attach to differences in mean deviation across the years each site was observed. Those differences reflect soil, management, cultivar and the years a trial happened to run rather than any response to weather, so the pooled coefficient estimates a quantity with no agronomic interpretation. The precipitation reversal is the clearest consequence: a single negative block spanning vegetative growth through kernel set would imply that rain damages a rainfed crop throughout its season, which the within-site fit contradicts.

## 4. DISCUSSION

In predictive yield modelling, when weather affects yield is usually decided before the data are consulted. Predictors enter predictive statistical models as coarse (*e.g*. seasonal or annual) aggregates, or as indices chosen for their relevance based on prior, independent knowledge. Both choices set a ceiling on what can be discovered: an effect confined to a fortnight cannot emerge from a seasonal mean, and an effect the researchers did not anticipate cannot emerge from a list of anticipated ones. We asked instead which specific periods of development the data themselves identify as critical, using continuous yield rather than yield anomalies or binary crop failure. The analysis recovered windows that maize physiology would anticipate: heat through silking and kernel set, and precipitation through kernel set. It also recovered one that analyses of this kind rarely report, excess precipitation early in the season. More importantly, it located the windows at finer resolution than stage-level knowledge provides, in units of 50 GDD which span only a few days, and ordered them by relative importance for yield.

The main offering of the pipeline is that it reduces the search space for weather covariates. As with the machine-learning stage in Sweet et al. [6], it identifies exactly the periods in which a weather variable should enter a predictive model as a covariate. The two approaches differ in where the analyst’s decisions sit. Ours are fixed before fitting and define the coordinate system in which the problem is posed: a base temperature and thermal-time ceiling, a bin width, and within-site centring. The strength of regularisation is then determined by cross-validation rather than chosen. None of these decisions restricts which features are candidates or which can survive as critical windows. Every bin enters the fit, and a single penalty governs selection. Multi-stage discovery instead places decisions inside the selection step itself – interval sampling, the screening model, the cross-validation scheme, the clustering metric – where they bear directly on what can be discovered; Sweet et al. [6] report that their choice of cross-validation strategy changed both the variables selected and test performance, though the other parameters they varied had little effect.

Our pipeline is deliberately short: discovery is a single fit. None of the conventional multi-stage discovery steps exists here, and no rule is required to assemble selected features into contiguous blocks because, importantly, contiguity follows from the fusion penalty itself rather than from a grouping applied afterwards. A further criterion enters only when critical windows are designated, where we apply a stability threshold to the fitted profile as a conservative measure. Because each stage of a discovery procedure is an opportunity for an analyst’s choice to shape what is found, a shorter procedure leaves more of the result to the data.

The critical windows describe the generalised response of the crop to the weather in the growing season rather than any specific system in which it is grown, having been recovered across sites differing widely in climate, season length, cultivar and management. That generality makes this a discovery pipeline rather than a prediction tool, and the division of labour is the useful one: the windows say what to measure and when, and a local predictive model would supply the magnitudes under local conditions. Because the bins are expressed in thermal time, they transfer without re-derivation—850 to 1000 GDD from sowing denotes the same developmental position in Kenya as in Iowa, which a calendar date does not. Two kinds of transfer follow. The windows themselves serve as a prior wherever no local analysis exists, which is most places. The procedure transfers to crops and regions where trial records exist but critical periods have not been established. A crop-wide baseline also makes local departures legible: a region in which a window is absent, or in which an additional one appears, points to something worth investigating: irrigation, a different maturity class, management efficacy, or a different limiting constraint. The most immediate use of our results is also the simplest: a predictive yield model operating at comparable, global scale can take these windows directly as its weather covariates, without a window-selection step of its own.

Reading local departures on the ruler of thermal time assumes that a bin denotes the same developmental stage at every site, and one of our simplifying design choices limits how far that assumption holds. We accumulate thermal time to a single ceiling of 1500°C-days for every trial, as a reasonable representation for maize. However, maize cultivars differ substantially in the thermal time they require to reach maturity: short-season cultivars complete grain fill well before that ceiling, while long-season material is still filling beyond that ceiling. The discrepancy is necessarily smallest in the early season and grows as thermal time accumulates, so the misalignment is concentrated in the later bins, which may represent late grain-fill at one site and post-maturity conditions at another. This bears on how the late-season precipitation windows should be read. For instance, bins 24, 25 and 30 did not survive the stricter minimum-years subsets, which is partially attributable to the loss of sites in the fit; cultivar heterogeneity and misalignment offer a competing explanation that applies to those bins specifically and not to the early or mid-season ones. The windows on which our conclusions rest, through silking and kernel set, fall where developmental alignment is best determined.

The windows, however, are affected by the sources of data that produced them. Our underpinning dataset consists mostly of well-managed trials, so the identified windows likely reflect the response of agronomically well-managed crops. This was a deliberate choice to discover weather effects while minimising other latent drivers. Critical windows under smallholder or input-limited conditions may differ. The coverage of maize growing areas in the underpinning dataset is uneven. While some regions are well covered, some are underrepresented, for example Australia, and there are fewer observations in Europe and South America. Still, the dataset covers wide-ranging agroecological zones, varieties and nitrogen application rates. Despite this variation in nitrogen management and genotype, critical windows were largely detectable and stable, which suggests that the signal is robust to these sources of heterogeneity. A further form of heterogeneity we do not test is temporal. A shared trend in technology or climate cannot account for the estimates (shown in Methods), but the absence of a trend does not establish that the weather-yield relationship itself held constant across four decades; we fit one coefficient per bin to the whole period, so the profiles describe an average relationship over that span rather than one shown to be stationary within it. Resolving whether a window has shifted or changed in strength would require longer per-site records than most of our sites provide.

We did not model the effect of cultivars because the trials record too many distinct cultivars to estimate separately, no consistent scheme groups recorded names into comparable classes, and their intended target environments are rarely documented. Leaving them unmodelled, however, does not make the panel’s cultivar composition uninformative. Cultivar trials exist to evaluate material bred for particular environments, targeting the vulnerabilities judged most limiting locally. The coefficients we recover therefore describe material already selected against many of these exposures, across many programmes and geographies. The persistence of a vulnerability need not mean that tolerance is unattainable, since a window may survive because the relevant event is rare, because selection favoured escape over tolerance, or because tolerant cultivars are not represented throughout the panel. Still, taken to its limit, cultivar improvement would remove these vulnerabilities altogether, so the windows that persist across this panel highlight the points in the life cycle where that work has furthest to go.

The windows discovered at silking and kernel set fall where maize is most consistently reported to be vulnerable. Heating around flowering has been shown to reduce kernel set in both temperate and tropical hybrids [23], and heat waves imposed at reproductive stages alter reproductive growth while the same treatment during vegetative stages leaves no lasting effect [1] – a stage-specificity our profiles reproduce without having been given it. The response has been traced to the physiological determinants of grain number [24] and to the failure of silk function under high temperature [25], and both are reviewed for maize sexual reproduction [26]. Sensitivity varies further with genetic background [27] and, in observed yields, with region and growth phase [28]; the same stage dependence holds across crops [29], and integrating a process model with observations highlights the nonlinearity of the yield response to temperature [2]. That the stages themselves carry the sensitivity is what makes locating them consequential, since shifts in phenology alone would not offset the yield losses a changing climate implies [30]. The early-season precipitation window we find is less often reported in analyses of this kind, but excess water around establishment is a recognised constraint with well-characterised physiology. Waterlogging induces hypoxia in the root zone, triggering aerenchyma formation and adventitious rooting while reducing stomatal conductance and accelerating senescence in the shoot [31]. Seedling-stage maize is especially susceptible, where most genotypes in one trial failed to establish under saturated soil [32].

The mechanisms through which weather deviations affect yield are multi-faceted, and our approach does not attempt to reconstruct them individually. For example, a deviation in temperature or moisture during a critical window may reduce yield by increasing a crop’s susceptibility to a pathogen, by directly damaging plant tissue, by shifting the timing of key developmental phases, or by altering the balance between photosynthesis and respiration [3,33]. These pathways are expected to operate simultaneously and interact during the growing season. Two further sources of blending affect the coefficients themselves. Temperature and water availability covary, so a coefficient on a temperature bin carries part of the moisture signal that accompanies it, and the reverse; and a coefficient absorbs the management response to the weather it describes (*e.g.* planting, or altered timing of operations and inputs), which within-site centring does not remove, since centring removes only time-invariant differences between sites. It is therefore important to emphasise that the windows identified in this study capture the combined net effect of these processes on yield rather than a single weather process. Disentangling their relative contributions would require biophysical process-based crop models or detailed experimental studies. What the profiles provide is the location and sign of the intervals where that net effect is strong enough to survive regularisation and resampling, which is the input such work requires rather than a substitute for it.

A pipeline of this kind is demanding of data, and this is its main practical limitation. Recovering thirty bin-level coefficients from within-site contrasts requires many sites observed over several years each, and collated trial data of that size exist for few crops and few regions. Process-based simulation offers a complement rather than a substitute: a crop model driven by observed weather over a factorial of sowing dates and cultivars yields a panel with coverage that observation cannot match, and the estimator would apply to it. Such a panel would serve to supplement coverage rather than to supply a known answer against which to check the procedure. Its limitation is that windows recovered from simulated yields reflect the response functions that the crop model encodes, and so inherit the assumptions of the model that generated them.

The value of our approach is therefore clearest where the agronomy is least settled. For maize at flowering, the critical windows we recover are already known, and their recovery serves mainly as evidence that the pipeline works. But the same pipeline applied to a less-studied crop or region, or a cropping system undergoing rapid change requires no prior hypothesis about which intervals matter. Only a yield panel, daily weather, and a phenological scale on which to place the bins are needed. Where the agronomy is already well known, the method confirms it and narrows down where within those stages the vulnerabilities sit. Where the agronomy is less well known, our approach offers a way to establish the vulnerability from the data.

## 5. AUTHOR CONTRIBUTIONS

Conceptualization: JSP, AMS. Data curation: SM, GO. Formal analysis: JSP. Methodology: JSP. Writing – original draft: JSP, AMS. Visualization: JSP. Writing – review & editing: JSP, AMS, SM, GO.

## 6. ACKNOWLEDGEMENTS

This work was carried out as part of the Global Burden of Crop Loss programme (http://croploss.org). We are grateful for financial support from the Gates Foundation and UK International Development from the UK government; however, the views expressed do not necessarily reflect their official policies. We thank the International Maize and Wheat Improvement Centre (CIMMYT) for providing data. We thank Alice Milne and Vasthi Alonso-Chavez from Rothamsted Research, and Dan Bebber from University of Exeter for their valuable feedback on the ideas.

## Notes

### Competing Interest Statement

The authors have declared no competing interest.

