## Supplementary Information for "Fused-LASSO discovery of critical weather windows for global maize yield"

**Table S1. Cross-validated regularisation and error reduction.** All fits use the within-site centred panel of 5,618 site-years from 1,681 sites, spanning 1981-2023. λ_min_ is the minimum of the cross-validation error curve averaged over ten repeats of 10-fold cross-validation. The range gives the smallest and largest λ_min_ across the individual repeats. Gain (%) represents the percentage reduction in cross-validated error evaluated at λ_min_. Fully fused represents the higher end of log(λ), i.e. strongest regularisation (right end of the curves in Fig. 3 of main text), analogous to a model using one season-aggregate weather predictor. Null is an intercept-only, no-weather model benchmark that predicts each held-out site-year by its site mean.

| **Variable** | **log(λ_min_)** | **Range over 10 repeats** | **Gain vs. fully fused (%)** | **Gain vs. null (%)** |
| --- | --- | --- | --- | --- |
| Precipitation | 3.76 | [3.35, 3.96] | 0.804 | 0.781 |
| Maximum temperature | 3.72 | [3.47, 4.23] | 1.231 | 3.682 |
| Minimum temperature | 3.63 | [3.43, 3.83] | 0.782 | 2.516 |
| Mean temperature | 3.40 | [3.40, 3.63] | 1.191 | 3.573 |

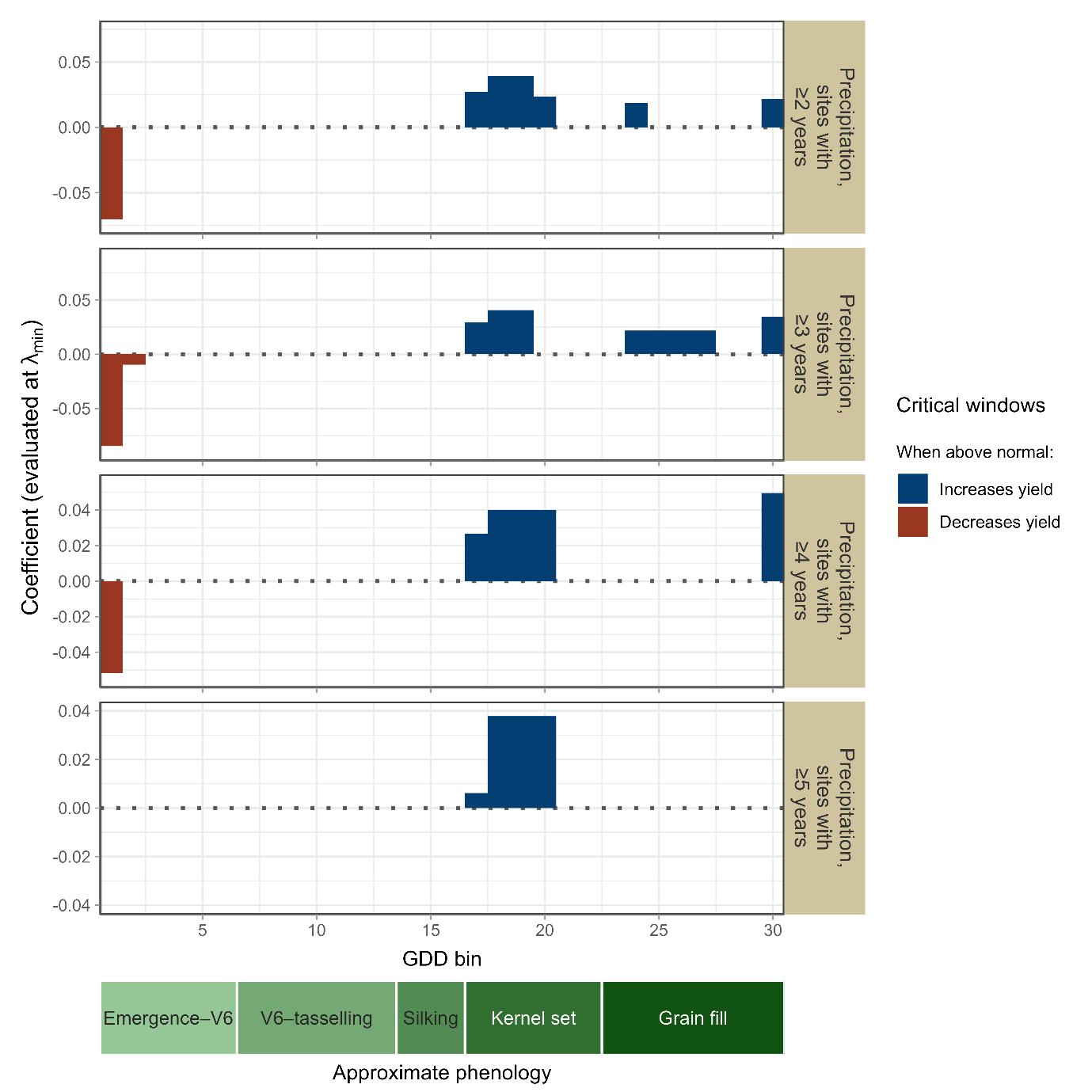

**Figure S1. Sensitivity of the precipitation windows to the minimum number of observed years per site.** Panels as in main Fig. 6, with rows showing sites observed in at least two, three, four and five years from top to bottom. Every row is evaluated at the main analysis’s λ_min_. The kernel-set window (bins 17-19) recovers stable positive coefficients in every subset, where above-normal rainfall during that time of the growing season is associated with higher yield. The early- and late-season windows do not survive the ≥5-year subset.

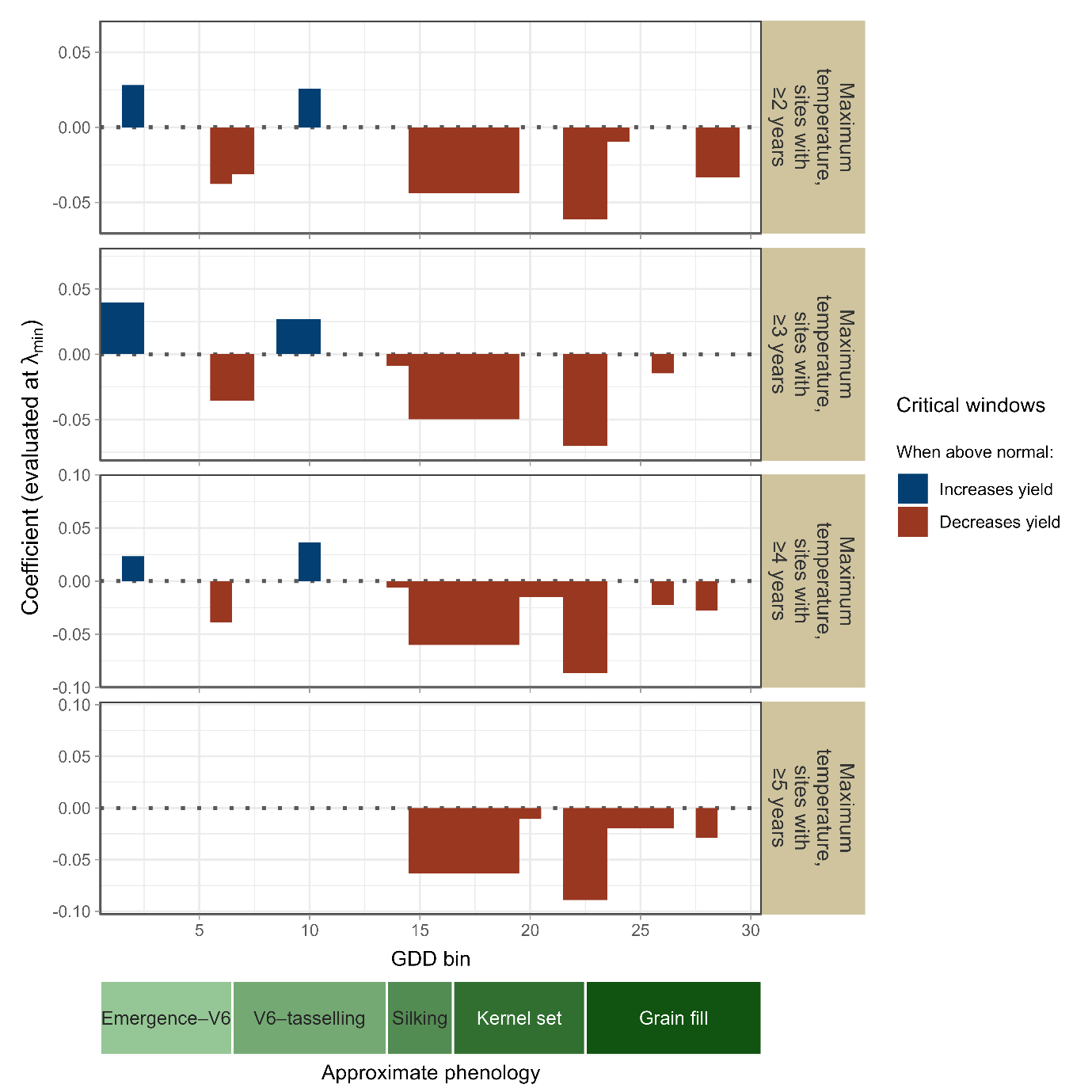

**Figure S2. Sensitivity of the maximum temperature windows to the minimum number of observed years per site**, with rows as in Fig. S1. The negative windows spanning silking to early grain fill (bins 15-19 and 22-23) recover stable coefficients in every subset, where above-normal maximum temperature is associated with lower yield. Early-season features erode as the criterion rises and are absent from the ≥5-year subset.

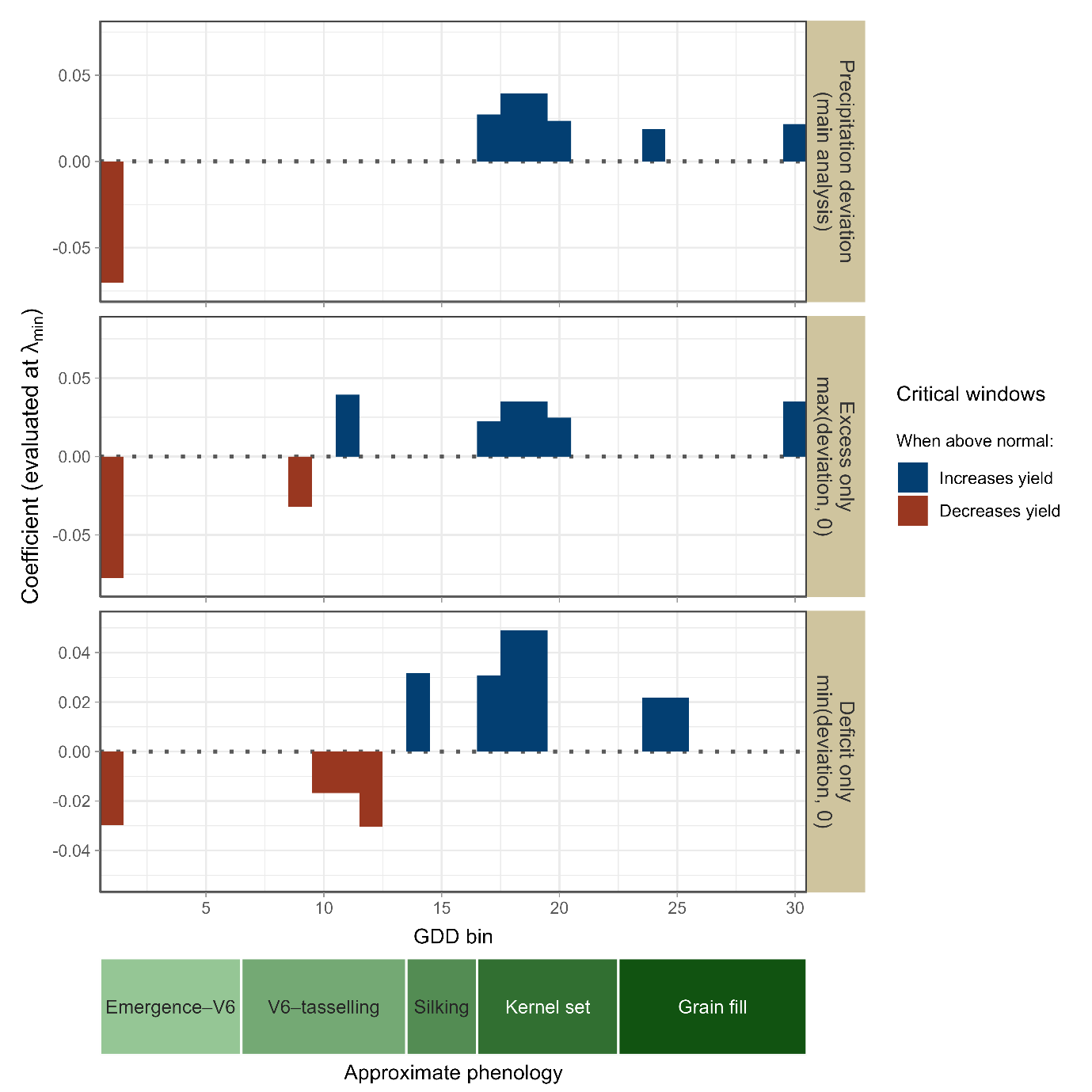

**Figure S3. Examining two sides of precipitation effects.** The top panel repeats the within-site precipitation analysis of Fig. 6 in the main text. The middle panel retains only positive deviations and the lower panel only negative deviations; the two parts sum to the predictor used in the top panel and share its sign convention, so that a positive coefficient means higher yield under wetter conditions in all three and vice versa. Both parts recover the earliest bin as negative and the kernel-set window (bins 17-19) as positive. Bins recovered in one part alone (bins 14 and 24-25 in the deficit fit) indicate a response confined to that tail.

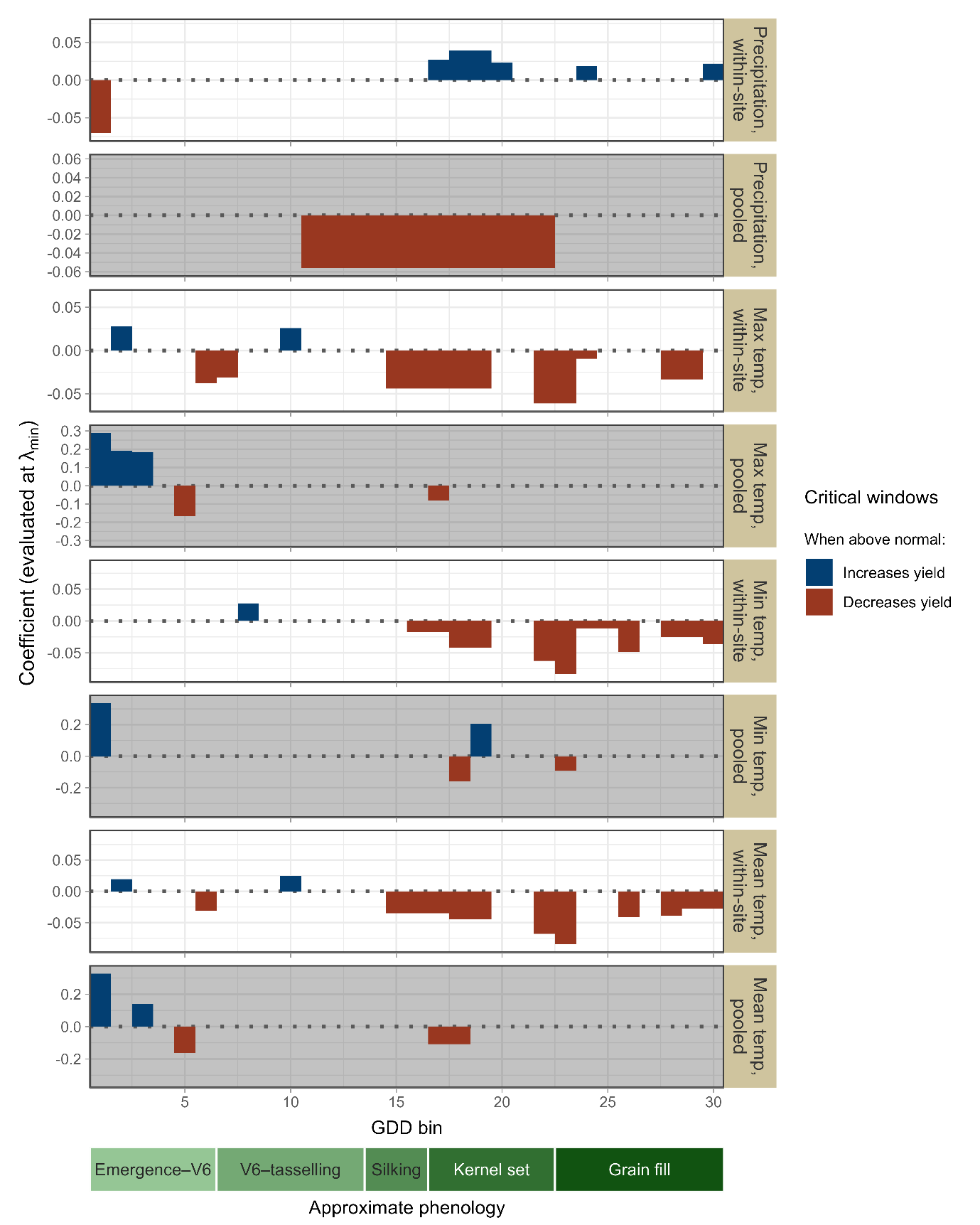

**Figure S4. Effect of within-site centring compared with pooling.** Rows alternate between the within-site fits of Fig. 6 (white background) and fits of the same data without centring (grey background). Both use the same 1,681 sites (those with ≥2 years of observations), so the comparison isolates centring. For precipitation, pooling collapses the profile to a single negative window spanning bins 11-22 with no internal structure, covering the bins where the within-site fit recovers positive coefficients. For the temperature variables the pooled fits recover several of the strongest within-site windows, but each also places large positive coefficients at the start of the season (bin 1 in all three, extending to bins 2-3 for maximum temperature and bin 3 for mean temperature), implying that above-normal heat around emergence raises yield. The pooled minimum temperature fit additionally reverses bin 19 to positive. Neither pattern is consistent with agronomic expectations.
